# Synchronized germination as an adaptive strategy to avoid frost and heat exposure risk across biomes

**DOI:** 10.64898/2026.12.27.776951

**Authors:** Marta Benito Garzón, Eduardo Vicente

## Abstract

**Aim:** Germination represents the first direct interaction between a seed and its environment, and is therefore a key process through which species may respond to warming. Despite its importance, a global assessment of tree germination adaptive responses to warming remains limited. We tested the hypothesis that germination synchrony, timing and proportion are largely driven by macroclimate, with species in the same biome exhibiting convergent thermal requirements.

**Location:** Europe, North Africa and South America

**Methods:** We compiled germination individual data from 82 tree populations belonging to 12 species from temperate, submediterranean, Mediterranean and subtropical biomes. We used Bayesian phylogenetic mixed-effects models and generalized linear mixed-effects models to analyse local adaptation and plasticity in germination synchrony, timing and proportion across species’ ranges. We further project the three germination traits within the species ranges under current and future conditions.

**Results:** We show that synchrony and timing display consistent adaptive patterns across biomes, reflecting shared strategies to avoid frost and heat stress. Temperate and montane species expressed high synchrony and late germination at colder temperatures whereas Mediterranean and subtropical species expressed high synchrony and early timing at warmer temperatures. Germination synchrony is highly plastic to temperature, indicating a widespread capacity to adjust germination spread to short-term climatic variability. In contrast, germination proportion shows divergent responses, with maladaptation to warming in temperate species but local adaptation in subtropical ones.

**Conclusions:** Germination synchrony, timing, and proportion emerge as key adaptive and plastic traits shaping early-stage tree responses to climate change. They are largely driven by macroclimate, with species in the same biome exhibiting convergent thermal requirements.

## 1 Introduction

Global change is reshaping environmental conditions at unprecedented rates, altering temperature regimes, precipitation patterns, and disturbance dynamics worldwide (Kim et al., 2022). As a consequence, many organisms are expected to shift their distribution ranges to track suitable climates (Lawlor et al., 2024). For long-lived sessile organisms as trees, the ability to adjust their distribution ranges and maintain viable populations depends critically on their adaptation and populations plasticity. Trees harbour great within-species variation for many traits (Savolainen et al., 2007), and they often adapt to local conditions (Leites & Benito Garzón, 2023), with marginal populations frequently showing maladaptation to current climate (Fréjaville et al., 2020). Furthermore, the future of forests trees depends critically on their capacity to regenerate, a multistage process beginning with seed maturation and germination (Walck et al., 2011). Germination represents the first direct interaction between a seed and its environment. It plays a pivotal role in determining regeneration success and range shifts under changing climates (Donohue et al., 2010). Yet germination climate responses remain poorly understood, constraining predictions of regeneration and species distributions (Rosbakh & Poschlod, 2015; Vicente & Benito Garzón, 2024).

Natural selection is expected to favour germination traits that help seedlings avoid unfavourable conditions (D’Aguillo & Donohue, 2023). In unpredictable or extreme habitats, such as deserts and alpine regions, natural selection often favors low synchrony in germination timing (i.e. asynchrony) as a bet-hedging strategy that spreads environmental risks over time and enhances long-term population survival (Abley et al., 2024; Fernández-Pascual et al., 2021). Indeed, germination asynchrony is usually observed in annual plants inhabiting desserts or mountains (Clauss et al., 2000; Gremer & Venable, 2014). On the contrary, a synchronous germination strategy may have evolved to prevent exposure to recurrent seasonal disturbances, such as winter frost or summer drought, and is expected to occur more frequently in trees with recalcitrant seeds that cannot form persistent soil seedbanks (Maleki et al., 2024). Additionally, germination synchrony may enhance early seedling survival through density-dependent interactions with neighboring heterospecific seedlings (Pesendorfer et al., 2021; Qin et al., 2020). Despite its importance, germination synchrony remains poorly explored in long-lived plants such as trees.

In addition to synchrony, germination phenology determines the environment in which the plant will develop, thereby conditioning seedling establishment (Gremer et al., 2020). Warm generally accelerates germination (Iler et al., 2021), with populations and species advancing germination under warming climates (Benito Garzón et al., 2024; Carme et al., 2026; Vicente & Benito Garzón, 2024). Shifts in germination timing can impair seedlings exposition to environmental hazards, potentially reducing recruitment success unless they can buffer the risk by spreading germination over longer time periods (Abley et al., 2024). Thus, the plasticity of germination synchrony and phenology may have evolved together to ensure fitness in plants inhabiting variable environments (Gremer et al., 2016). For instance, in temperate and cold-origin species and populations, earlier germination under warming increases the risks of exposing seedlings to winter frosts. In this context, lower synchrony in response to warming may have been selected to spread such risk. Conversely, in seasonally warm and dry climates, selection may have favored both earlier and more synchronous germination in response to warming, maximizing seedling emergence and early development before the onset of summer drought (Fig. 1). Yet, this potential adaptive link between germination time and synchrony remain unexplored.

**Figure 1.**
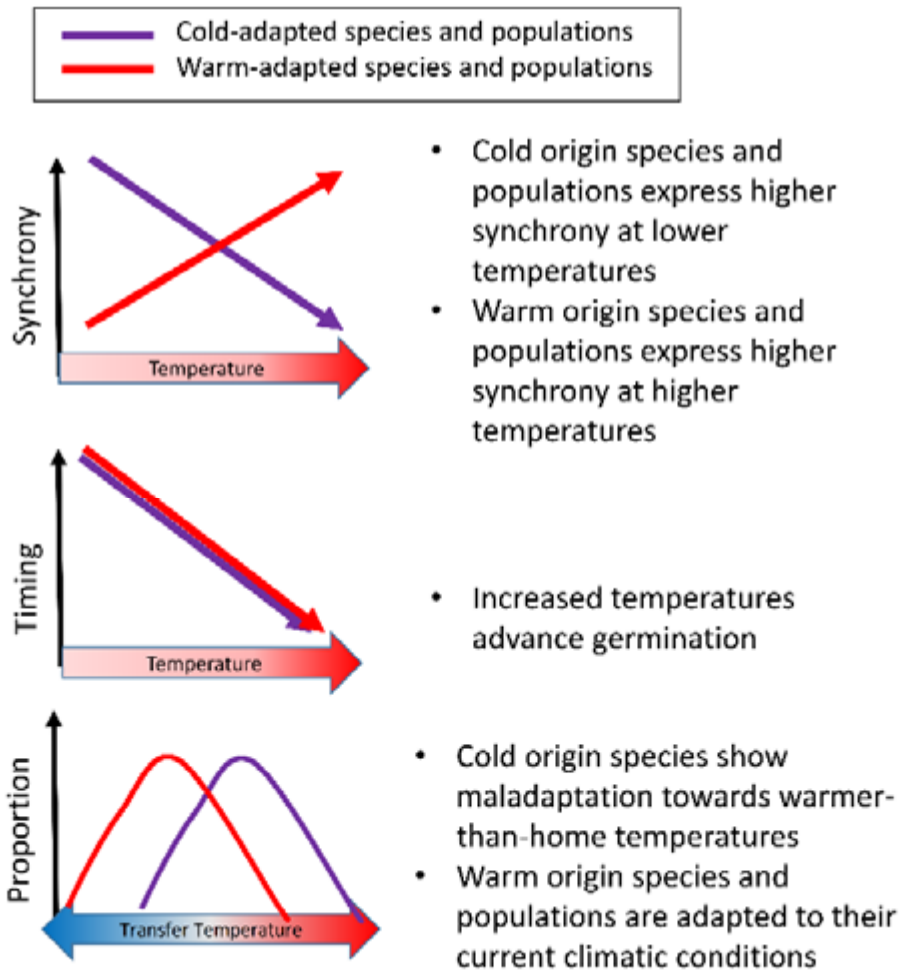
Expected germination synchrony, timing and proportion responses to warming depending on populations and species climatic origin.

Population germination success determine the seedling recruitment and ultimately regeneration (Baskin & Baskin, 2001; Donohue et al., 2010). Germination is generally a warm-cued trait, with increasing temperatures promoting higher germination rates until a threshold is reached (Lamont & Pausas, 2023; Maleki et al., 2024). This threshold varies between populations and species, with warm-adapted species from tropical origin generally showing higher adaptation to local climates than those from cold or mild-adapted species from Mediterranean, temperate and mountain biomes (Vicente & Benito Garzón, 2024).

Our main goal was therefore to investigate the evolutionary strategies of germination synchrony, timing and proportion to warming temperatures in trees across populations, species and biomes (Fig.1). To this aim, we compiled germination synchrony, timing and proportion of 82 tree populations belonging to 12 montane, temperate, Mediterranean and subtropical species germinated under laboratory conditions in at least three different temperatures in translocation experiments. We analyzed population synchrony, timing and proportion in germination across seed origins’ and sowing temperatures with mixed-effects models. Our specific research questions were (Fig.1): i) Are germination synchrony and timing adaptive traits across biomes? If this is true, they should provide the environmental conditions favoring seedling survival, which may change depending on each species and populations origin. Populations and species from warm origins may have evolved to avoid summer heat risk with early germination together with high synchrony whereas populations and species from cold origins may have evolved to avoid frost risk by combining high synchrony and late germination (Gremer et al., 2020). ii) Does germination synchrony express plasticity to temperature to enable bet-hedging strategies to adjust germination to unpredictable changes? If this occurs, synchrony in germination should vary across temperature gradients to adjust in the short-term (Abley et al., 2024). iii) Is germination proportion of populations adapted to current climatic conditions? Germination proportion is generally adapted in tropical species, whereas it displays maladaptation towards warmer climate for temperate and Mediterranean (Vicente & Benito Garzón, 2024).

## 2 Material and Methods

### 2.1 Germination compilation

We compiled tree individual germination from 12 forest tree species experiments performed on at least three different controlled temperatures from at least three populations per species. For species with dormant seeds, dormancy had been previously released through stratification. Germination data from *Abies alba*, *Acer pseudoplatanus*, *Fagus sylvatica*, *Quercus petraea*, *Quercus pubescens* and *Quercus suber* comes from OptGERM database (DOI: 10.5281/zenodo.22043408). Germination data from *Quercus canariensis*, *Quercus ilex*, *Quercus coccifera*, *Quercus robur*, *Quercus suber*, *Peltophorum dubium* and *Pinus sylvestris* (Table 1; Supplementary Table S1) come from published experiments compiled in (Vicente & Benito Garzón, 2024). We extracted the percentage of germination by population and sowing temperature. When the information was only available in the figures, we used the Webplotdigitizer 4.6 online tool (Rohatgi 2022, https://automeris.io/WebPlotDigitizer) to extract the values.

**Table 1.**
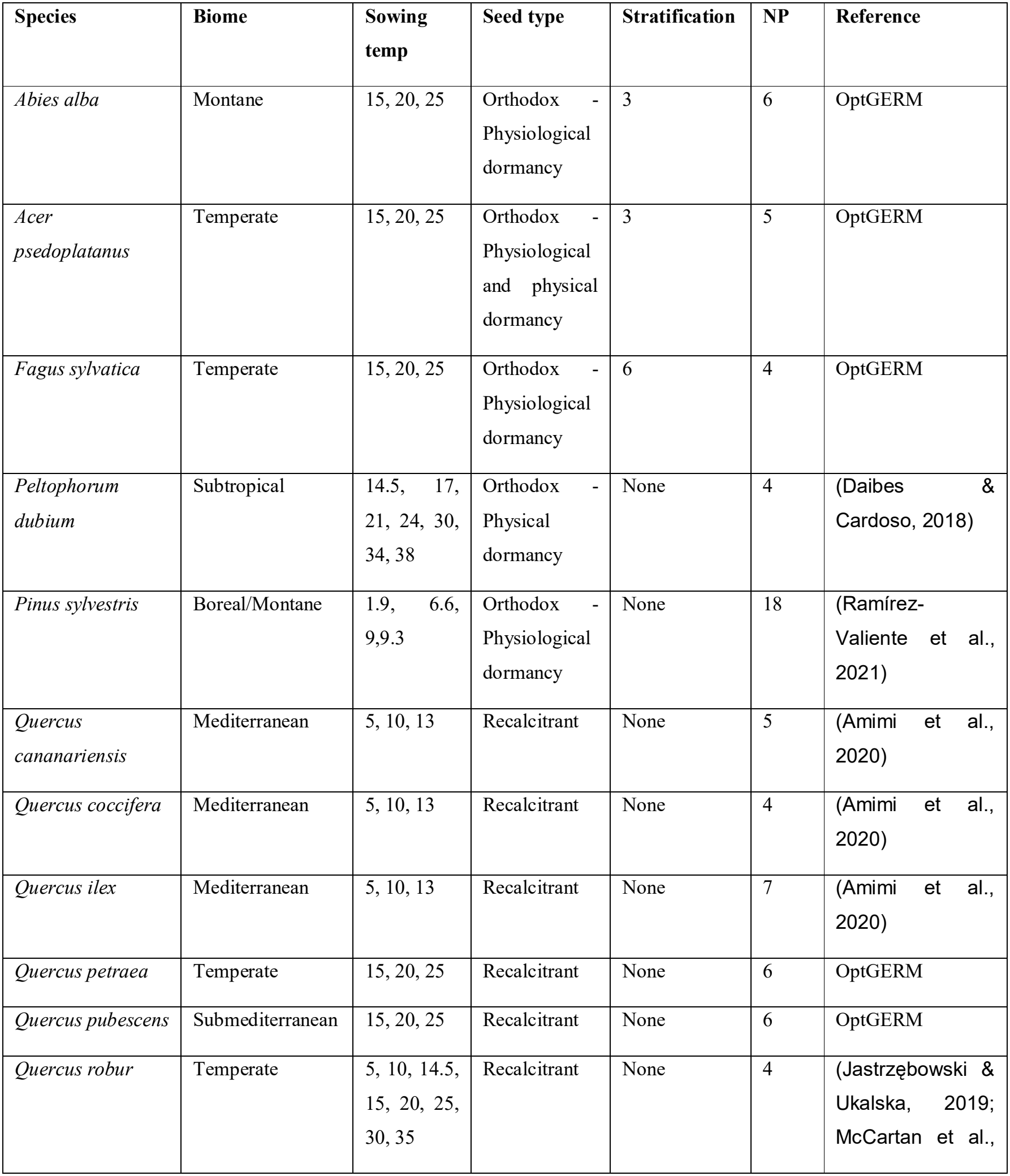
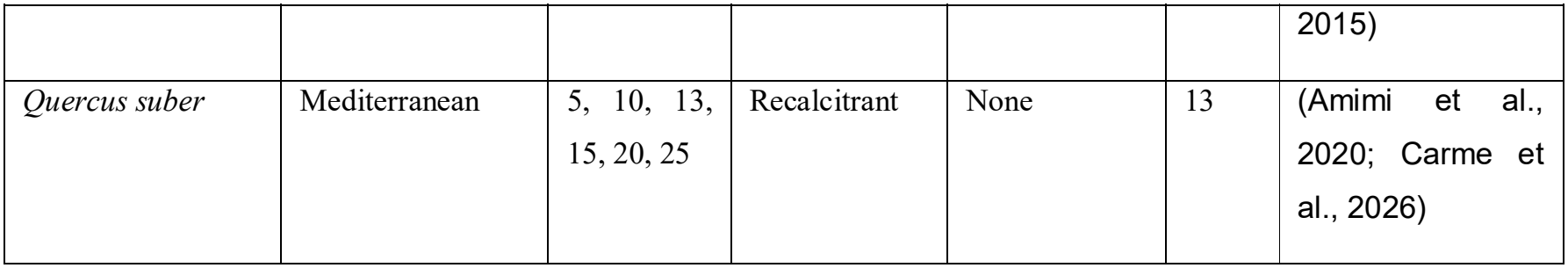
General description of the species used for the analysis. **Species** = species used for germination analysis; **Biome** = biome where the species inhabit in natural conditions; **Sowing temp** = sowing temperatures in the experiments; **Stratification** = duration of the stratification period for the dormant species considered in number of weeks; **NP** = number of populations tested in each experiment (detailed information by provenance is specified in Table 2); Reference = data sources.

### 2.2 Synchrony estimation

We calculated germination synchrony by population and sowing conditions using the Z index (Ranal & Santana, 2006). The *Z* index of synchrony quantitatively reflects synchrony events over time. It ranges from 0 to 1, with *Z*=0 denoting complete asynchrony and *Z*=1 complete synchrony in the population. It is calculated as follows:

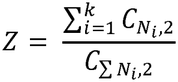

Where *N_i_* is the number of seeds germinated at the i-th interval; *C_Ni_*_,2_ is the number of unique pairs of seeds germinated at time i, and *C*_∑*Ni*,2_ is the total number of possible seed pairs among all germinated seeds. We used the *germinationmetrics* 0.1.8 R package to calculate the *Z* germination synchrony index (Aravind et al., 2023).

We tested the potential differences in synchrony between recalcitrant and orthodox seeds (Table 1) with an ANOVA.

### 2.3 Climate selection

We used 37 ClimateDT variables describing seed origin (1901 - 1960; Supplementary Table S2; Marchi et al., 2020) and applied PCA to identify key predictors of germination synchrony, timing and proportion, including sowing temperature. Germination synchrony shared a common climatic driver across species, whereas percentage and timing were species-specific; accordingly, we fitted a single model for synchrony and species-specific models for timing and proportion.

### 2.4 Representativeness of populations’ origin within the climatic niche of the species

We inspected the representativeness of populations’ origin and the temperatures tested in the sowing experiments within the thermal niche of each species by plotting the mean average temperature across the species ranges, the temperature of germination experiments, and the temperature of the seed origin (Fig.2).

**Figure 2.**
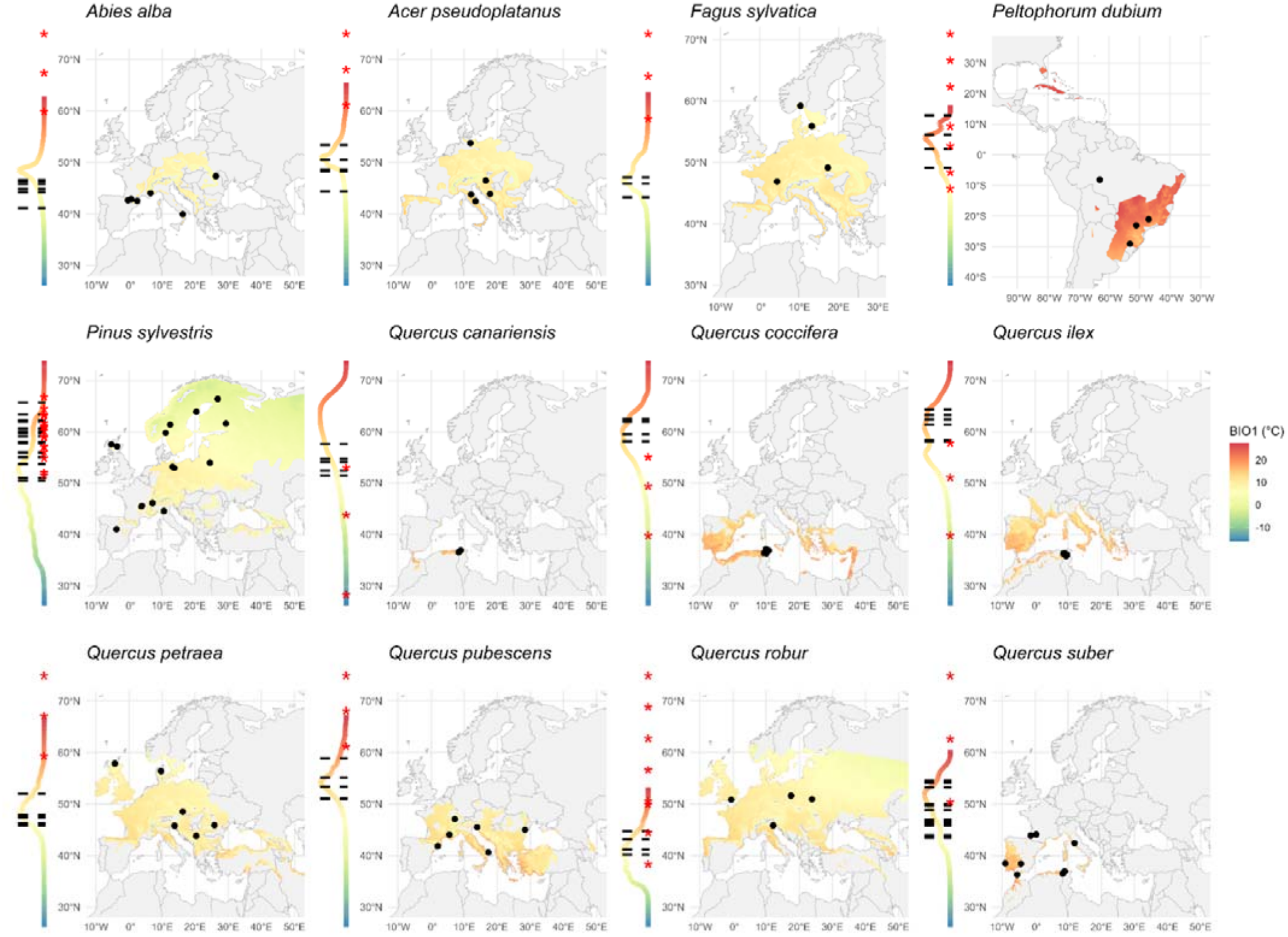
Species distribution within the annual mean temperature range (BIO1). Black circles showed sampled populations. Density plots reflect the temperature range across the distribution ranges, with vertical black lines indicating the seed origins’ temperature and red asterisks the experimental temperature for germination.

### 2.5 Mixed-effects models of germination proportion and synchrony

We used mixed-effects models to analyze the effect of warming on germination synchrony, timing and proportion across populations and species. For the case of synchrony we used a Bayesian phylogenetic generalized linear model including all the species and provenances. For the germination timing and proportion we used frequentist generalized mixed-effects species-specific models because their structure changed among species. The selection of the seed origin climate variable was iteratively tested by the DIC and AIC criteria for Bayesian and frequentists models, respectively. The percentage of the variance of the models was assessed by the R^2^M and R^2^C for the fixed and fixed and random effects, respectively. Model validation was assessed by posterior predictive checks for Bayesian models and by leave-one-out cross validation after hundred model runs and then evaluated with R Pearson for frequentist ones. The synchrony model was performed with the MCMCglmm R package (Hadfield, 2010)and timing and proportion models with the *lme4* package.

#### 2.5.1 Synchrony model

We defined our model structure with one climatic variable for the seed origin, the sowing temperature, and the interaction between both climatic variables as fixed-effects. Species identity was included as a random effect with a covariance structure defined by a phylogenetic relatedness matrix (inverse relatedness matrix, A⁻¹), allowing for non-independence among species due to shared evolutionary history. The phylogenetic matrix was calculated using the *v.phylomaker* R package (Jin & Qian, 2019). The model took the following form:

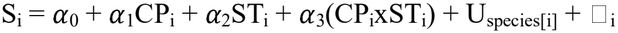

Where:

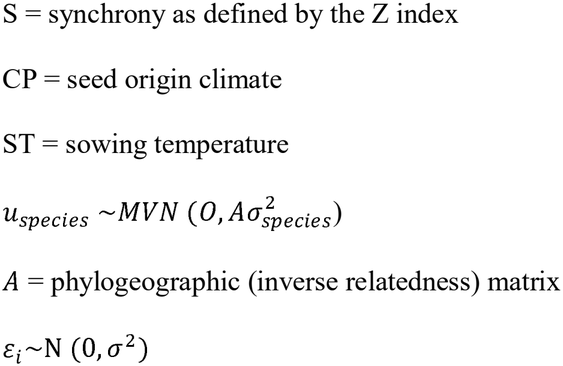

The model was fitted using Markov chain Monte Carlo (MCMC) sampling. We ran the model for 13,000 iterations with a burn-in period of 3,000 iterations and a thinning interval of 10, resulting in 1,000 posterior samples for inference. Convergence and adequate mixing of the MCMC chains were assessed visually. Posterior distributions were used to estimate parameter means and 95% credible intervals.

#### 2.5.2 Germination timing models

We defined one model structure for all the species with one climatic variable for the seed origin, the sowing temperature and their interaction as fixed-effects. The random effects included the population. We fitted one single model for each species. The model took the following form:

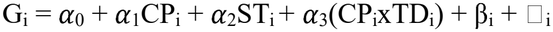

Where G = germination timing (days to germinate); CP = seed origin climate; ST = sowing temperature; β = random effects (seed origin) and ε = residuals. CPxST is the interaction between CP and ST.

#### 2.5.3 Germination proportion models

We defined one model structure for all the species with one climatic variable for the seed origin, a climatic transfer distance (TD) calculated as the difference between the sowing temperature and the temperature at the seed origin, the quadratic effect of the transfer distance with the rational that there is an optimum temperature that maximizes the percentage of germination and the interaction between the seed origin climate and the climatic transfer distance as fixed-effects. The random effects included the population. We fitted one single model for each species. The model took the following form:

We defined a model structure with a transfer climatic distance.

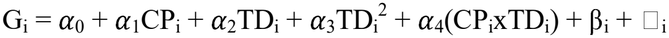

Where G = percentage of germination by population; CP = seed origin climate; TD = transfer distance calculated for the seed origin and sowing temperature; β = random effects (seed origin nested to species) and ε = residuals. CPxTD is the interaction between CP and TD.

#### 2.5.4 Germination synchrony, timing and proportion spatial predictions for current and future conditions

We use the synchrony, percentage of germination and germination timing mixed-effects models to spatially predict these germination traits across species ranges for those species for which the models were successfully fitted (Significant t-values: −2 ≥ t values ≥ 2). European and North Africa distribution maps were taken from (Caudullo et al., 2017). The distribution map of *Peltophorum dubium* in the Americas was created using the native occurrences observed in GBIF (www.gbif.org). We used the ClimateDT raster projections for current (2011 - 2020) and future (2071-2100 SSP5-8.5 scenarios averaged from GFDL-ESM4, IPSL-CM6A-LR, MPI-ESM1-2-HR, MRI-ESM2 and UKESM1 climatic models; (Marchi et al., 2020)).

## 3 Results

The average germination and synchrony largely varied between species populations, with recalcitrant *Quercus* species and *Peltophorum dubium* reaching the highest germination rates (Supplementary Table S1). Norway *Fagus sylvatica* population was completely asynchronous, whereas several populations from *Quercus coccifera* and *Quercus ilex* presented synchronies almost reaching 0.5. *P. sylvestris* took the longest time to germinate and *F. sylvatica* the shortest (Supplementary Table S1).

Differences in germination synchrony between dormant and recalcitrant species were not significant (p-value = 0.6; Supplementary Fig. S1).

### 3.1 Germination synchrony model

The most important seed origin variable explaining synchrony was the maximum temperature of the warmest month (MTWM), which allowed us to perform a single Bayesian phylogenetic fixed-effect model including all the species. The Bayesian phylogenetic mixed model showed a strong interaction between MWMT and temperature at sowing on synchrony (posterior mean = 0.054, 95% CrI [0.033, 0.076]; Table 2). In contrast, the main effects of MWMT and sowing temperature alone were weak and their credible intervals overlapped zero (Table 2).

**Table 2.** Bayesian phylogenetic generalized linear mixed-effects model (MCMCglmm) assessing the effects of mean warm-month temperature (MWMT), sowing temperature (SowTemp), and their interaction on synchrony (Sync). Predictors were standardized prior to analysis. Posterior means and 95% credible intervals (CrI) are based on 1,000 posterior samples after burn-in and thinning. Fixed effects are shown as posterior estimates from the model. Random effects include species-level variation structured by phylogenetic relationships and residual variance. Model fit includes the Deviance Information Criterion (DIC) and marginal (R²M) and conditional (R²C) R² values. R²M and R²C values are estimated from posterior medians with 95% credible intervals.

| **Fixed effects** | **Posterior mean** | **95% CrI** |
|---|---|---|
| Intercept | 0.179 | [-0.157, 0.528] |
| MTWM | 0.026 | [-0.004, 0.059] |
| SowTemp | 0.020 | [-0.005, 0.040] |
| MWMTxSowTemp | 0.054 | [0.033, 0.076] |
| **Random effects** | **Variance** | **95%CrI** |
| Species (Phylogeny) | 0.070 | [0.003, 0.164] |
| Residual | 0.020 | [0.017, 0.023] |
| **Model fit** | **Values** | **95%CrI** |
| DIC | -452.97 |  |
| R<sup>2</sup>M | 0.06 | [0.01,0.15] |
| R<sup>2</sup>C | 0.73 | [0.45,0.91] |

Species identity explained a moderate proportion of variance (σ² = 0.070, 95% CrI [0.003, 0.164]; Table 2), indicating phylogenetic structuring of synchrony responses, while residual variance was comparatively low (σ² = 0.020, 95% CrI [0.017, 0.023]; Table 2).

The R2M had a posterior median of 0.06 (CrI [0.01, 0.15]; Table 2), and the R2C was estimated as a 0.73 (CrI [0.45, 0.91]; Table 2),

Most species displayed an increased in germination synchrony along seed origin temperatures, with higher synchrony from those seeds coming from warmer origins, with warmer origins showing a more stepped cline (*A.alba*, *A.pseudoplatanus*, *F. sylvatica*, *Q. petraea*, *Q. pubescens*, *Q. robur*, *Q.suber*). In the case of *Q. robur* and *Q. suber* this cline was only detected when seeds were sown in warm conditions (Supplementary Fig. S2). *P. sylvestris*, *Q. canariensis*, *Q. coccifera*, *Q. ilex* and *P. dubium* did not display a clear cline across the seed origin MWMT (Supplementary Fig. S2).

Overall, populations from species from temperate and montane biomes decrease their synchrony in germination along with sowing temperatures (*A.alba*, *A.pseudoplatanus*, *F.sylvatica*, *P.sylvestris, Q. petraea*), whereas those from tropical and Mediterranean origins increased their synchrony along with sowing temperatures (*Peltophorum dubium*, *Quercus canariensis*, *Q. coccifera*, *Q. ilex*, *Q.suber*) (Fig. 3). *Quercus pubescens* and *Q. robur* showed an intermediate behavior in synchrony, with some populations increased their synchrony along with the sowing temperature whereas others showed the opposite pattern, decreasing their synchrony along the sowing temperature range (Fig. 3).

**Figure 3.**
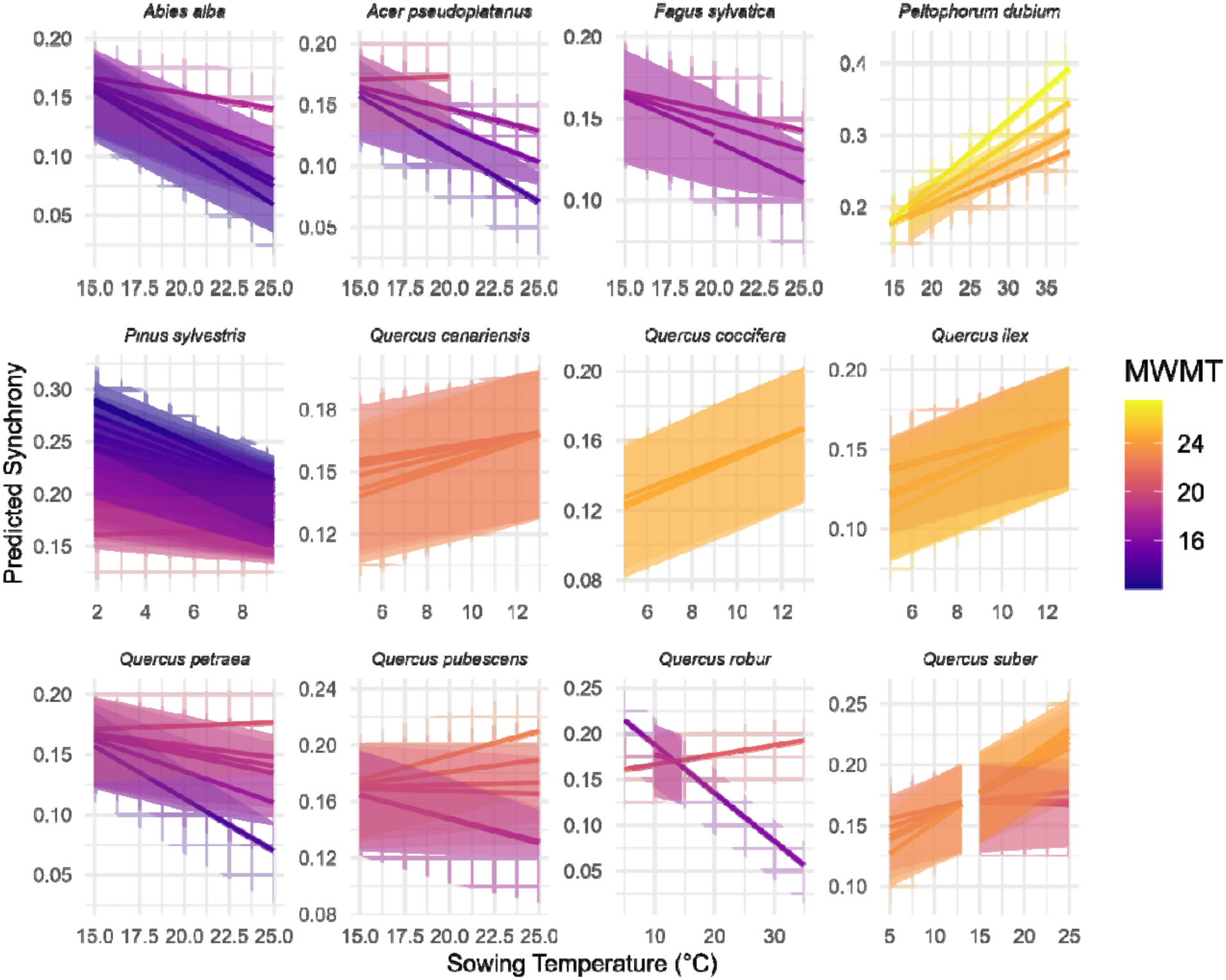
Effects of sowing temperature (x-axis) and population (lines) on synchrony (y-axis) as predicted by the Bayesian phylogenetic generalized linear mixed-effects model (MCMCglmm) (Table 2). The different lines represent the populations included for each species ordered by the Mean Warmest Month Temperature of the seed origin (MWMT). Note that the axis have different scales for each species.

### 3.2 Germination timing models

The most important variables of seed origin varied among species: MCMT for *A.alba*, BIO4 for *A.pseudoplatanus*, BIO8 for *F.sylvatica*, BIO12 for *P.dubium*, BIO3 for *P. sylvestris*, BIO2 for *Q. canariensis*, BIO6 for *Q. coccifera* and *Q. pubescens*, BIO19 for *Q. ilex*, BIO17 for *Q. suber* and BIO11 for *Q. petraea* (Supplementary Table S3). The variance explained by the fixed-effects, R^2^M, ranged between 0.01 for *P. sylvestris* and *Q. petraea* and 0.59 for *Q. coccifera*. The variance explained by the fixed-and random-effects, R^2^C, ranged between 0.11 for *P. sylvestris* and 0.61 for *Q. coccifera*. The R Pearson goodness of fit estimate ranged from 0.28 for *P.sylvestris* and 0.79 for *Q. coccifera*. The *Q. robur* model did not converge.

Germination timing systematically decreased along with temperature, except for some populations of *A. pseudoplatanus* and *Q. petraea* (Supplementary Fig. S3).

### 3.3 Germination proportion transfer distance-based models

The most important variables of seed origin varied for each species considered: BIO5 for *A. alba* and *F. sylvatica*; BIO2 for *Acer pseudoplatanus*; MSP for *Peltophorum dubium*; PAS for *Pinus sylvestris*; BIO 8 for *Quercus canariensis*; MOP for *Quercus coccifera*; BIO15 for *Quercus ilex*; BIO3 for *Quercus robur*; BIO9 for *Quercus suber*; BIO11 for *Quercus petraea* and *Q. pubescens* (Supplementary Table S4). The variance explained by the fixed-effects, R^2^M, ranged between 0.06 for *P. sylvestris* and 0.59 for *Q. pubescens*. The variance explained by the fixed-and random-effects, R^2^C, ranged between 0.06 for *P. sylvestris* and 0.94 for *Q. petraea*. The R Pearson goodness of fit estimate ranged from −0.155 for *Q. coccifera* and 0.79 for *F. sylvatica*.

We only plotted models for species having significant models (−2 ≥ t values ≥ 2): *A. pseudoplatanus*, *F. sylvatica*, *P. dubium*, *Q. robur*, *Q. suber* and *Q. pubescens* (Supplementary Table S4). All significant models presented a negative quadratic effect of the TD, indicating an optimum temperature for germination proportion by species and population (Supplementary Fig. S4). *A.pseudoplatanus*, *F. sylvatica* and *Q. suber* showed their optimum in germination for positive TD, regardless the population. All *P. dubium* populations presented their optimum around the zero transfer distance. The optimum in germination strongly varied between populations for *Q. robur* and *Q. pubescens*. *Q. robur* Italian population presented its optimum at a negative TD, England and K populations presented their optimum at a zero transfer distance and S population showed it optimum at about 20°C of positive TD. French, Romanian, Swiss, Spanish and Slovenian *Q. pubescens* populations presented an optimum in germination at a positive TD, whereas the Italian population presented its optimum approximately at a zero TD (Supplementary Fig. S4).

### 3.4 Germination synchrony, timing and proportion predictions for 2100 across species niches

Overall, the spatial predictions in germination synchrony, timing and proportion for 2100 showed similar patterns for species belonging to different biomes (Supplmentary Figs. S5, S6 and S7). Fig. 4 shows an example for four species belonging to temperate (*F. sylvatica*), submediterranean (*Q. pubescens*), Mediterranean (*Q. suber*) and subtropical (*P. dubium*) biomes. Temperate, Mediterranean and subtropical species showed the expectations described in Figure 1. Mediterranean *Quercus* (*Q. canariensis*, *Q. coccifera*, *Q. ilex* and *Q. suber*) and subtropical species *Peltophorium dubium*, were predicted to increase their synchrony under future climatic projections, whereas temperate species (*A.alba*, *A. pseudoplatanus*, *F. sylvatica*, *P. sylvestris, Q. petraea*) all decrease their synchrony under future climatic projections (Supplementary Fig. S5). The submediterranean species *Q. pubescens* predictions for the three germination traits changed over the species distribution range (Supplementary Figs. S5, S6 and S7).

**Figure 4.**
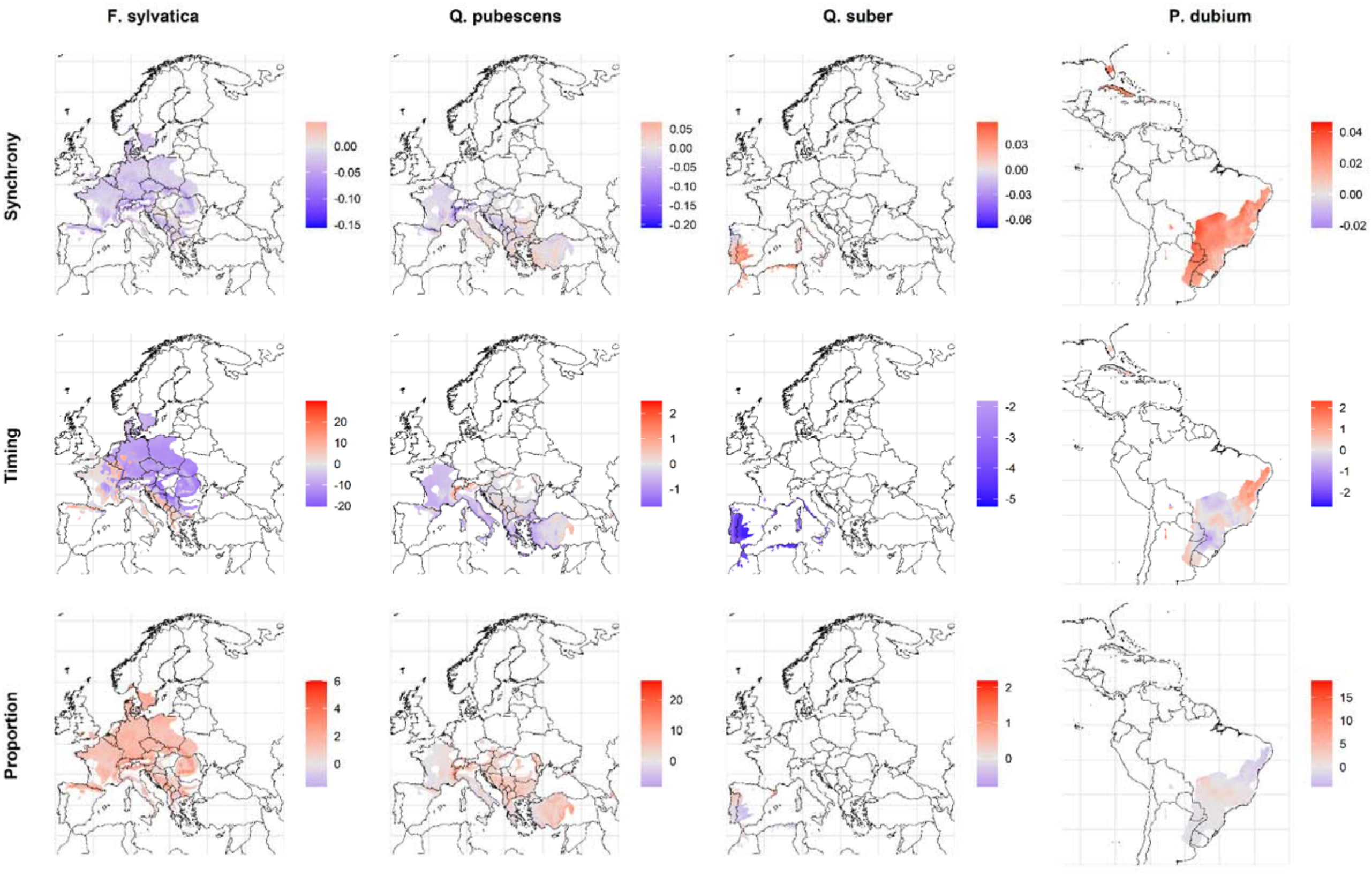
Differences in germination synchrony, timing and proportion projections of *F.sylvatica*, *Q.pubescens*, *Q. suber* and *P. dubium* calculated between 2100 (2071-2100 SSP5-8.5) and present climatic conditions (2011 – 2020).

The differences in germination timing in spatial projections between the future and current conditions indicated an overall advanced germination due to warming (Supplementary Figure S6). *A. pseudoplatanus* displayed a predicted delay in germination in the east and south-east part of its range; *P. dubium* timing was also predicted to delay in the northernmost part of its range (Supplementary Fig. S6).

The differences in germination proportion between future and current climatic scenarios are low. *A.pseudoplatanus, F. sylvatica* and *Q. pubescens* spatial prediction displayed an overall increase in germination proportion, whereas very small changes in germination proportion were predicted across *P. dubium* and *Q. suber* ranges (Supplementary Fig. S7). *Q. robur* presented a west-east contrasted pattern, with decreased germination proportion in the West an increased for the East and North-east of its range.

## 4 Discussion

Overall, our results expand the idea that macroclimate is a primary driver of germination adaptation strategies at the global scale (Fernández-Pascual et al., 2021; Rosbakh et al., 2023; Vicente & Benito Garzón, 2024). Species within the same biome exhibit convergent thermal requirements for germination synchrony, timing, and proportion (Figs. 1 & 4). The consistent patterns observed in synchrony and timing likely reflect shared adaptive strategies to avoid frost and extreme heat risk. Moreover, the plasticity observed in the germination synchrony suggests that most tree species would adjust through bet-hedging strategies to short-term, unpredictable temperature fluctuation as those expected under climate change. Finally, germination proportion adaptation to warmer-than-home temperatures of temperate species contrasts with locally adapted subtropical and Mediterranean species which would potentially decrease their germination success under warming.

### 4.1 Germination synchrony and timing have evolved to minimize exposure to recurrent early-summer heat and spring frost, depending on the species’ and populations’ origin

We expected that, if germination time and synchrony had evolved together, cold-origin seeds would germinate later and more synchronously under cold conditions to minimize frost risk (Fig. 1). This pattern was supported in temperate and montane species (*A.alba, A.pseudoplatanus, F.sylvatica, P. sylvestris* and *Q. petraea*) which expressed high synchrony and delayed germination under cold temperatures (Fig. 3, Supplementary Fig. S3). Synchrony decreased when sown at warm conditions, consistent with asynchronous germination as a risk-spreading strategy (Simons, 2011). Particularly, warming advanced germination, potentially increasing seedling exposure to late-winter or early-spring frosts in these species. Under such conditions, reduced synchrony enables a bet-hedging strategy to spread this risk over time.

Our findings in Mediterranean and tropical species (*Q. canariensis, Q. coccifera, Q. ilex, Q. suber* and *P. dubium*) also support that germination synchrony and timing have evolved together to avoid summer heat and drought, in this case combining early germination along with high synchrony (Fig. 3; Supplementary Fig. S3). This would maximize seedling emergence before summer while extending the time period available for growth and root development. This coordinated response between germination time and synchrony may be of particular importance for recalcitrant species, whose seeds rapidly lose viability upon desiccation and therefore cannot delay germination beyond the dry season (Maleki et al., 2024). Indeed, earlier and synchronous germination has been reported for warm-origin seeds of *Quercus pagoda* (Hawkins, 2019) and *Q. suber* (Carme et al., 2026).

We found similar adaptive patterns at the intraspecific level, with populations from warmer climates germinating more synchronously than those from colder origin when seeds were sown under warm conditions. The warmest-origin *Q. robur* population increased germination synchrony along warming whereas colder origin populations showed the opposite pattern (Fig. 3). Intra-specific differences were also pronounced in *Q. suber,* with warm-origin populations showing high germination synchrony at warm sowing temperatures, whereas cold-origin populations remained asynchronous all along the sowing temperature gradient, highlighting contrasting plastic responses among populations (Fig. 3). Notably, cold-origin populations of this species showed almost no plasticity across the wide thermal range (going from 5 to 25°C). In *Q. pubescens*, both warm- and cold-origin populations exhibited high plasticity whereas mild-core populations showed no changes along sowing temperatures. This pattern aligns with the common expectation that populations at climatic margins tend to be more plastic because they experience more variable or suboptimal conditions than core populations (Briceño et al., 2025; Valladares et al., 2014). As occurred at the specific level, we argue that *Q. pubescens* intra-specific differences between warm and cold populations’ synchrony may have evolved to minimize exposure to recurrent heat or frost events than are more frequent at the edges of the species’ ranges. *Q. canariensis*, *Q. coccifera* and *Q ilex* did not shown significant differences in synchrony among populations. This absence of genetic differentiation is likely related to the very narrow thermal and geographical gradients represented by the sampled populations (less than 2°C and populations coming only from Tunisia).

Taken together, the inter- and intra-specific differences observed in germination synchrony and timing suggest that they are widespread adaptive traits shaped by local climatic pressures. Their direction and magnitude vary across species’ and populations’ depending on whether heat or frost constitutes the dominant recurrent stress (Abley et al., 2024; Fernández-Pascual et al., 2021). Further, the plasticity in germination synchrony may enable most tree populations and species to adjust to short-term, unpredictable temperature fluctuations, which is consistent with observations in other taxa (Gremer et al., 2016).

### 4.2 Germination synchrony did not depend on the seed storage strategy

Bet-hedging strategies are often associated with orthodox seeds, in contrast to recalcitrant storage strategies (Amimi *et al*. 2020a; Maleki *et al*. 2024). However, our results did not show significant differences in germination synchrony between orthodox and recalcitrant seeds. However, the asynchrony inherent to orthodox seeds is based on their capacity to tolerate desiccation and form soil seed banks, allowing them to spread the risk of germination failure over extended time periods, often spanning several years (Pausas et al., 2022; Zhang et al., 2022). Our study focuses on germination synchrony once the process of germination has begun (i.e. when seeds are already imbibed and dormancy has been broken), showing that seed storage strategy does not determine the magnitude of germination synchrony under these conditions. Moreover, orthodox seeds exhibited similar adaptive and plastic relationships between germination synchrony and time as recalcitrant seeds. This suggests that, for species with orthodox seeds, the adaptive value of germination synchrony does not only rely on spreading germination across years, but also on modulating environmental risk exposure within the same seed cohort once germination has begun.

### 4.3 Evidence for thermal maladaptation in germination proportion in temperate trees

Our findings for germination proportion support the idea that macroclimate is a primary driver of germination success strategies at the global scale (Rosbakh et al., 2023; Vicente & Benito Garzón, 2024), and that species exhibit convergent thermal requirements when occupying similar biomes (Fernández-Pascual et al., 2021). Temperate species in our study exhibited thermal maladaptation in germination proportion when exposed to warmer-than-home temperatures. This pattern has also being observed in other temperate species, including angiosperms such as *Acer saccharum*, *Robinia pseudoacacia* and *Maytenus boaria* (McCarragher et al., 2011; Solarik et al., 2016; Vicente & Benito Garzón, 2024). and conifers such as *Picea engelmannii*, *Pinus contorta, P. ponderosa* and *Pseudotsuga menziesii* (Hsu et al., 2024). Indeed, warm-cued germination has been pointed out as an strategy in cold environments to prevent autumn germination in dormant seeds (Fernández-Pascual et al., 2021). These results align with patterns observed for tree growth in temperate biomes: maladaptation to warmer conditions is often most pronounced at the cold edges of species’ ranges (Fréjaville et al., 2020). This is commonly attributed to gene flow from warmer, central populations towards colder margins, which can hinder local adaptation (Davis & Shaw, 2001).

In contrast, subtropical species *Pelthophorum dubium* showed local adaptation and narrower thermal tolerance than temperate and Mediterranean species. Its optimal germination temperature closely matched seeds climatic origin, implying that even small temperature increments could reduce germination, thus making this species very vulnerable to climate change. This is in agreement with previous studies showing that tropical and subtropical trees already function near their upper thermal limits in germination(Sentinella et al., 2020; Vicente & Benito Garzón, 2024) and in functional traits such as xylem hydraulics (Tavares et al., 2023) and leaf physiology (Cunningham & Read, 2003). Species having evolved in relative stable tropical climates generally show reduced thermal tolerance compared to those growing on more seasonal biomes (Perez et al., 2016), making tropical species particularly vulnerable to climate change.

Mediterranean and submediterranean species showed marked population-level differences in germination adaptation. Warm *Quercus suber* and *Q. pubescens* populations were adapted to local conditions whereas colder ones displayed a slight maladaptation towards warmer-than-home climates, which would be attributed to gene flow from core populations (Savolainen et al., 2007). Similar results have been reported for *Aesculus hippocastanum* and *Pinus heldreichii* (Vicente & Benito Garzón, 2024), suggesting that cold origin populations of Mediterranean and submediterranean species would follow similar patterns in germination adaptation than those found for temperate species.

### 4.4 Germination projections of synchrony, timing and percentages under global warming

Our spatial predictions of germination synchrony, timing and proportion under the 2100 SSP5-8.5 scenario species reflect both plasticity and adaptation of the populations to climate across species ranges (Benito Garzón et al., 2019). These predictions support our initial expectations (Fig. 1; Fig. 4 showing an example of species per biome; see Supplementary Figs. S6, S7 & S89 for all species predictions), indicating that: i) Temperate and montane species would decrease their synchrony and advance their germination timing under warming, which would increase their chances to survive under unpredictable warmer conditions; Furthermore, these species would potentially increase their germination proportion as they are adapted to warmer-than-home conditions; ii) Mediterranean and subtropical species would also advance their germination timing and potentially increase their synchrony under warming conditions, taking thus advantage of this strategies to avoid early drought. Mediterranean and subtropical species, however, show narrower thermal niches in germination proportion and are locally adapted to their homer conditions, which would lead to a decrease in their germination proportion under warming conditions.

Although our results show a positive perspective for germination under warming conditions for montane and temperate tree species, additional challenges depending on their seed nature need to be considered (Finch-Savage & Leubner-Metzger, 2006; Hudson et al., 2015; Wyse et al., 2018; Wyse & Dickie, 2017). Many cold and temperate species (*A.alba*, *A.pseudoplatanus*, *F. sylvatica* and *P. sylvestris* in our study and in general (Fernández-Pascual et al., 2021)) exhibit physiological dormancy, whereby germination is mostly regulated by environmental cues such as cold winters needed to break dormancy (Baskin & Baskin, 2001; Finch-Savage & Leubner-Metzger, 2006). Therefore, an increase in winter temperatures can impede the chilling conditions necessary to fulfill dormancy requirements, likely decreasing the germination proportion (Carr et al., 2024; Gremer et al., 2020; Poughon et al., 2025), and hence the possibilities to regenerate of these species. In addition, recalcitrant species (including *Q. petraea* and *Q. robur* which are widespread in European temperate forests) are particularly sensitive to drought events following seed fall that can prevent them from encountering the water availability conditions required for successful germination unless epicotyl dormancy is present, as in some oaks (Wyse & Dickie, 2017).

## Author contributions

MBG and EV conceived the manuscript; MBG performed the data analysis and modeling work and wrote the first version of the manuscript. MBG and EV reviewed and edited the final manuscript.

## Data availability statement

Germination data from *Abies alba*, *Acer pseudoplatanus*, *Fagus sylvatica*, *Quercus petraea*, *Quercus pubescens* and *Quercus suber* comes from OptGERM database ((Benito Garzón et al., 2026); https://zenodo.org/records/22043408). Germination data from *Quercus canariensis*, *Quercus ilex*, *Quercus coccifera*, *Quercus robur*, *Quercus suber*, *Peltophorum dubium* and *Pinus sylvestris* come from published experiments compiled in (Vicente & Benito Garzón, 2024; https://zenodo.org/records/13759761)

